# Cortical Signatures of an Inverse Cascade of Synchronization

**DOI:** 10.64898/2026.12.04.771468

**Authors:** Youngjo Song, Jiayu Chen, Vince D. Calhoun, Armin Iraji

**Author notes:** **Address correspondence to:** Youngjo Song, Ph.D. 55 Park Place, 18th Floor, Atlanta, GA 30303, Armin Iraji, Ph.D. 55 Park Place, 18th Floor, Atlanta, GA 30303.

## Abstract

The collective dynamics of neurons in the brain have been hypothesized to be self-organized, whereby large-scale brain organization (e.g., long-range phase synchrony) emerges from distributed neural interactions at smaller scales. Yet the mechanism underlying this self-organization has remained elusive. Here, we report signatures of an *inverse cascade* in human cortical activity, in which nonlinear wave interactions transfer synchronization from smaller to larger spatial scales in a nonequilibrium state. Using whole-brain resting-state blood-oxygenation-level-dependent signals from 951 participants, we estimated the mean field (local order parameter) of cortical oscillators, which quantifies local synchronization, and calculated its spectrum and flux-related statistics. Across wavelengths of 57–135 mm, the spectrum scaled approximately as a power law in wavenumber with an exponent of −2, and the estimated nonlinear flux was directed toward larger scales and formed a plateau. These findings suggest that an inverse cascade contributes to sustaining large-scale synchrony.

## Article

The brain is a complex system of billions of interacting neurons. One of its most striking properties is the emergence of order at scales far larger than any single neuron, exemplified by long-range phase synchronization spanning the cortex [1, 2]. Like many natural systems, the brain is viewed as self-organized: coherent global function and behavior arise without requiring a single controlling center [3, 4], as distributed neural interactions give rise to large-scale coherent activity that supports information processing such as perception, learning, memory, speech, and motor control, collectively termed cognition [4–8]. Yet the dynamical regime governing this organization remains elusive.

Recent work suggests that the brain operates in a turbulent regime [9]. Turbulence is the multi-scale, chaotic, spatiotemporally irregular dynamics of nonlinear, far-from-equilibrium systems sustained by continuous external input [10–12]. Although often associated with disorder, turbulence can also give rise to large-scale order [11, 13, 14]. Its defining feature is a scale-to-scale transfer of a conserved quantity, such as energy. The quantity is injected at one scale, *cascades* through an intermediate range known as the *inertial range*, and is dissipated at another scale [10, 11]. Within the inertial range, the same net flux passes through each intermediate scale (i.e., wavelength), and no single scale is privileged in the transfer. The spectrum thus follows a power law (e.g., Kolmogorov’s *k*^−5/3^ law [15]).

The direction of transfer is determined by the system’s conserved quantities. For example, in three-dimensional (3D) fluids, energy typically cascades from large to small scales; in two-dimensional (2D) fluids, the conservation of an additional quantity (enstrophy) allows energy to cascade from small to large scales, referred to as *inverse cascade*, which produces coherent macroscopic structures from local fluctuations [16]. Wave turbulence theory extends this picture to nonlinear interacting waves, in which the inverse cascade of waveaction (the wave analogue of particle number) can drive condensation into large-scale coherent states in classical optical waves and Bose gases [12, 17, 18] (see also [19]). An inverse cascade is therefore a generic self-organizing mechanism that builds large-scale order from small-scale interactions. If the brain is turbulent, an inverse cascade would offer a natural mechanism for its self-organization. Studies of turbulent brain dynamics have identified turbulence-related properties of local phase synchronization (e.g., [20–24]), for example, time-lagged correlations across adjacent coarse-graining levels [20] and multifractality [23]. However, whether synchronization is transferred toward larger spatial scales has not been directly measured in large-scale cortical dynamics. To address this, we applied a mean-field approach to cortical blood-oxygenation-level-dependent (BOLD) signals to extract synchronization dynamics and then applied the flux-related statistics of wave turbulence to them, observing multiple, consistent lines of evidence for an inverse cascade in the cortex.

## Results

### Temporal coordination field (TCF)

The cerebral cortex can be modeled as a system of coupled oscillators, whose collective dynamics give rise to large-scale brain activity [25–27]. Here we treated the cortex as a field of sufficiently dense oscillators and focused on the infraslow oscillatory dynamics observable in BOLD signals (0.01–0.1Hz). Using a large resting-state fMRI dataset from the Human Connectome Project (HCP; N=951), we extracted the instantaneous phase at each cortical mesh vertex via the Hilbert transform (see Methods). At each vertex, this phase indicates where the local BOLD signal lies in its infraslow oscillatory cycle.

To extract the average deterministic dynamics of the oscillators by filtering out their statistical and observational fluctuations, and to quantify local synchronization, we employed local Kuramoto order parameter, defined as the mean field of oscillators [28, 29] (Figure 1a, b). Briefly, the order parameter at location ***x*** is a weighted average of all oscillator phases except that at ***x***, with weights given by the coupling strengths *G*(***x***, ***x***^′^) between the oscillator at ***x*** and the others, thus quantifying the collective phase it effectively experiences (see Figure 1b). When the oscillator distribution is sufficiently dense, it satisfies mean-field theory [28], allowing the interactions between the oscillator at ***x*** and all others to be reduced to an interaction between that oscillator and the mean field at ***x*** (Figure 1b). The mean field therefore largely determines the underlying oscillator dynamics and even subordinates them where synchronization is strong, thereby capturing their collective coordination (see [25]).

**Figure 1.**
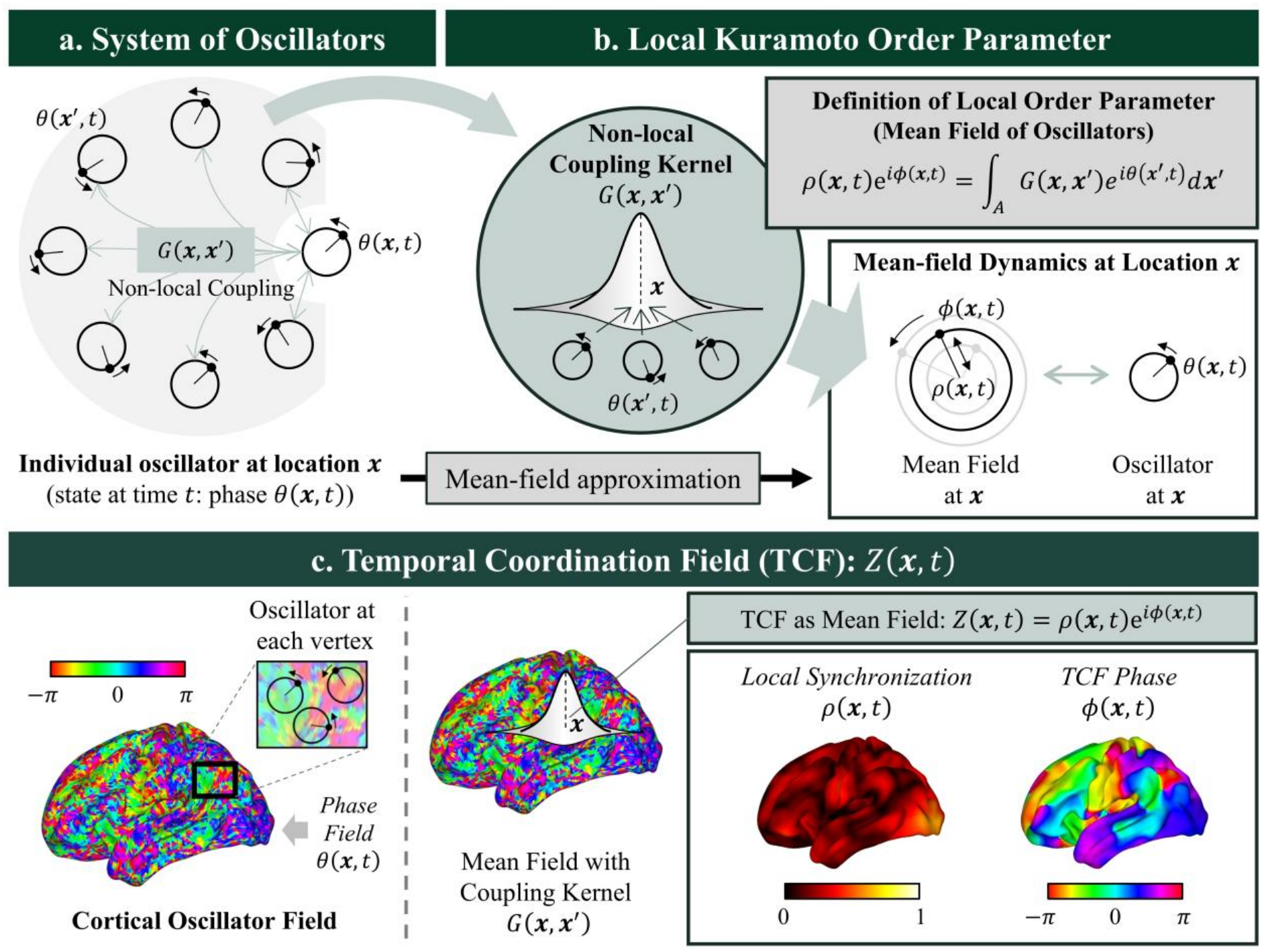
The temporal coordination field (TCF) as a mean field of cortical oscillatory dynamics. **(a)** Cortical activity is modeled as a system of oscillators, with each oscillator at location ***x*** carrying an individual phase *θ*(***x***, *t*) interacting with others through the coupling kernel *G*(***x***, ***x***^′^). **(b)** Local Kuramoto order parameter (i.e., mean field) summarizes the phases across the cortex, weighted by the coupling kernel, into a single complex order parameter *ρ*(***x***, *t*)*e^iφ^*^(***x***,*t*)^ at location ***x***. Thus, its magnitude *ρ*(***x***, *t*) captures the net synchronization of the other oscillators that one at ***x*** experiences, while its phase *φ*(***x***, *t*) captures their dominant phase near ***x***. **(c)** Applied to the cortex, this yields the temporal coordination field *Z*(***x***, *t*) = *ρ*(***x***, *t*)*e^iφ^*^(***x***,*t*)^ . Left: the underlying phase field *θ*(***x***, *t*) obtained via the Hilbert transform of the BOLD time-series. Middle: *Z*(***x***, *t*), calculated by spatially convolving the phase field with the coupling kernel *G*(***x***, ***x***^′^), approximated by EDR [30]. Right: the resulting magnitude field *ρ*(***x***, *t*), capturing local synchronization across the cortex, and the phase field *φ*(***x***, *t*), capturing its locally dominant phase organization. See Methods for details.

We applied this mean-field framework to the cortical phase field derived from BOLD signal (Figure 1c; see Methods). For the coupling strength between oscillators, we approximated anatomical connectivity using the exponential distance rule (EDR) [30] (see Methods). We chose the EDR because it not only predicts the cortico-cortical structural connectivity distribution [30] but also yields better modeling results for neural signals than tractography [31, 32]. The resulting mean field *Z*(***x***, *t*) = *ρ*(***x***, *t*)*e^iφ^*^(***x***,*t*)^ at location ***x*** and time *t*, which we term the temporal coordination field (TCF), is a complex-valued quantity whose magnitude *ρ*(***x***, *t*) reflects the degree of local synchronization near ***x*** at time *t* and whose argument *φ*(***x***, *t*) represents the average phase near ***x***. See Supplementary Videos 1 and 2 for example time-series of the TCF magnitude *ρ*(***x***, *t*) and phase *φ*(***x***, *t*), respectively.

### Power-law synchronization spectrum

A cascade exhibits power-law spectral organization across spatial scales. To examine this in the cortex, we calculated the waveaction spectrum of TCF by decomposing *Z*(***x***, *t*) into generalized Fourier components *Ẑ*(*k*, *t*) using the eigenmodes of the Laplace-Beltrami operator (Δ*Z*), which naturally account for the folded geometry of the cortical surface [31] (see Methods). Here, *k* = 2*π*/*λ* denotes the wavenumber, with *λ* representing the wavelength associated with each eigenmode. The waveaction spectrum is given by *n*(*k*) = 〈|*Ẑ*(*k*, *t*)| 〉*_t_*, where 〈⋅〉*_t_* denotes temporal averaging. Since the TCF captures the local synchronization of cortical oscillators, *n*(*k*) quantifies how this synchronization is distributed across spatial scales; we therefore refer to it as the *synchronization spectrum*.

The synchronization spectrum showed two power-law regimes, with a transition near a wavelength of 54–55 mm (Figure 2a; left hemisphere, 54.39 mm; right hemisphere, 55.07 mm) that was stable across bootstrap resamples to within the current wavenumber resolution (see Methods). At larger scales (smaller wavenumbers), it followed a power law close to *k*^−2^ in both hemispheres (95% CIs of the exponent: left, [–2.04, –2.03]; right, [–2.07, –2.05]). This may reflect the Rayleigh–Jeans (RJ) spectrum of the nonlinear Schrödinger equation (NLS)—the thermal-equilibrium spectrum through which a cascade can proceed in 2D, a state known as a warm cascade [33] (see also [12] and Discussion). At smaller scales, it followed a power law close to *k*^−4^ (95% CIs: left, [–4.18, –4.16]; right, [–4.13, –4.11]). The change in exponent at this scale suggests that distinct dynamics govern these two spatial scales.

**Figure 2.**
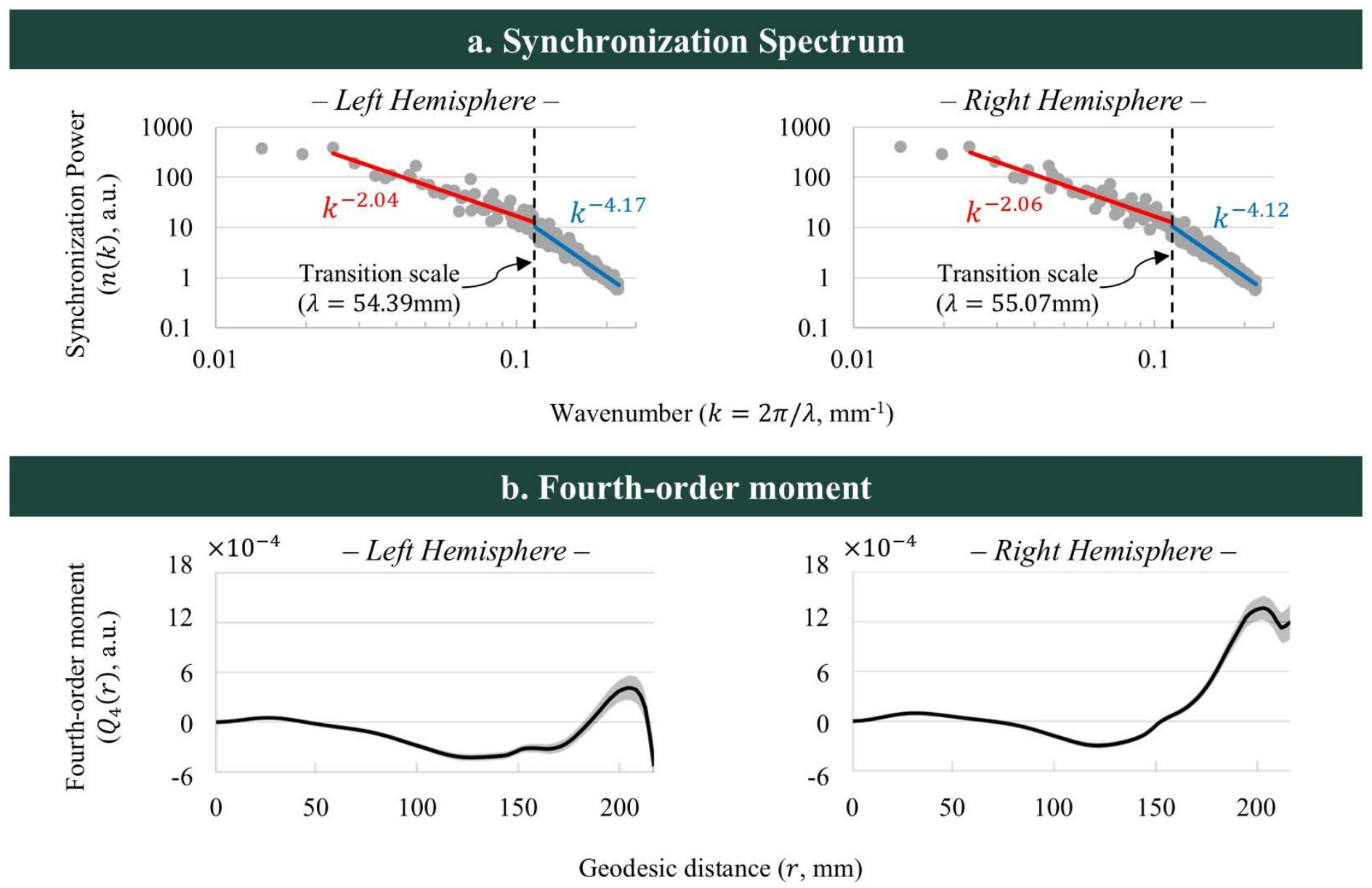
Spectral organization and fourth-order moment of the TCF. **(a)** Synchronization spectrum *n*(*k*) of the TCF for the left and right hemispheres, obtained by projecting the TCF onto Laplace–Beltrami eigenmodes and averaging |*Ẑ*(*k*, *t*)|^2^ over time and participants (N = 951). Grey dots denote individual modes. Red and blue lines show the best-fitting curve of the group-averaged spectrum: two-segment power law (see Methods), and the dashed line marks the fitted transition scale. See main text for the associated statistics. **(b)** Fourth-order moment *Q*_4_(*r*) = 2 Im〈*Z*^∗^(***x***_1_, *t*)|*Z*(***x***_2_, *t*)|^2^*Z*(***x***_2_, *t*)〉 as a function of geodesic distance *r*. Black lines denote the group-averaged values across participants (N = 951), and grey shading denotes the 95% confidence intervals (CIs).

To rigorously assess this spectral structure, we fit several different curve types—a single power law, a single exponential, two power laws with an arbitrary transition scale, and two exponentials with an arbitrary transition scale—under both additive and multiplicative noise models (see Methods). The two-power-law model provided the best fit (Supplementary Figure 1), supporting the scale-free organization of the TCF. Moreover, when the same mean-field and decomposition procedures were applied to phase-shuffled surrogates (see Methods), the power spectrum exhibited exponential decay rather than a power law (Supplementary Figure 2). Finally, when the spectrum was estimated directly from *e^iθ^*^(***x***,*t*)^, without applying the coupling kernel, the two-power-law model remained as the best fit, and the transition persisted at nearly the same scale (left hemisphere, 54.39 mm; right hemisphere, 54.77 mm; Supplementary Figure 3). Together, these controls indicate that the observed power-law structure and its transition arise from the cortical dynamics, rather than spatial smoothing by the coupling kernel or geometric artifacts in the Fourier decomposition.

### Fourth-order moment in TCF

We next calculated the fourth-order moment of the TCF, following [34]. As noted above, the power-law spectrum and its exponent suggest a plausible cascade scenario in a 2D cortical system, but the spectrum alone does not distinguish an active cascade state from a thermalized (no flux) state since both can exhibit *k*^−2^. One statistic that can distinguish the two is the fourth-order moment, *Q*_4_(*r*) = 2 Im〈*Z*^∗^(***x***_1_, *t*)|*Z*(***x***_2_, *t*)|^2^*Z*(***x***_2_, *t*)〉, averaged over all location pairs (***x***_1_ and ***x***_2_) separated by distance *r* and time *t*. This quantity captures amplitude-weighted phase lead-lag and becomes zero at thermal equilibrium (see Supplementary Result 1 for proof). In a nonlinear Schrödinger (NLS) system, *Q*_4_(*r*) directly corresponds to the waveaction flux [34], thereby indicating the existence and direction of the waveaction cascade. *Q*_4_(*r*) of the TCF was significantly different from zero and varied systematically along geodesic distance *r* in both hemispheres (Figure 2b). The non-zero value indicates that the cortex is not in thermal equilibrium and that the TCF carries significant amplitude-dependent phase lead-lag structure (potentially reflecting cross-scale transfer). Furthermore, *Q*_4_(*r*) crossed zero twice at roughly similar distances in the two hemispheres (approximately 50 mm and 180 mm in the left, and 70 mm and 150 mm in the right), suggesting that the lead-lag structures change near these scales. The first zero crossing (50–70 mm) lies close to the transition of synchronization spectrum at a wavelength of 54–55 mm (Figure 2a), although these distances do not map directly onto eigenmode wavenumbers, since relating a distance *r* to a wavenumber range presupposes isotropy, which the cortical surface violates.

This structure was absent in two surrogate controls (Supplementary Figure 4). First, a mean field constructed from phase-shuffled data with the same spatial kernel yielded *Q*_4_(*r*) ≈ 0. Second, spectrum-preserved surrogates of the TCF, which randomize the phases of the Fourier coefficients *Ẑ*(*k*, *t*) while preserving the amplitude distribution and waveaction spectrum *n*(*k*) (see Methods), also yielded *Q*_4_(*r*) ≈ 0. Thus, these results indicate that the observed fourth-order moment structure depends on higher-order spatiotemporal organization among spatial modes, rather than from the cortical geometry, the spatial kernel, synchronization spectrum, or the mere distribution of amplitudes (i.e., degree of synchronization) across spatial modes.

### Upscale synchronization fluxes in the cortex

To resolve the direction of transfer across scales, we calculated the waveaction flux of the TCF (i.e., synchronization flux), which requires specifying the nonlinear term in the evolution equation. For nonlocally coupled oscillators subject to noise—which includes a class widely used to model neural population dynamics at each brain region (e.g., Kuramoto model [35] or nonlocally coupled Stuart–Landau [36] or FitzHugh–Nagumo oscillators [37]; see also [26])—the dynamics of mean field reduces to the complex Ginzburg–Landau equation (CGLE) near the onset of collective oscillation (i.e., Hopf bifurcation) [28, 29]:

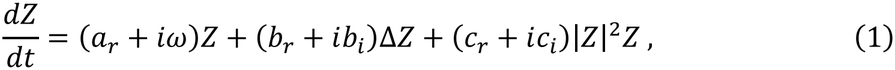

yielding a cubic nonlinearity |*Z*|^2^*Z*. The coefficients for real parts (*a_r_* , *b_r_* , *c_r_* ) describe growth or dissipation, *ω* is an oscillation frequency, and the imaginary parts *b_i_* and *c_i_* are linear and nonlinear dispersion; with the imaginary parts alone, the dynamics become conservative (see [38] for details). This form is generic: because only phase differences, not the absolute phase, are physically meaningful in interactions among oscillators, the dynamics should be invariant under a global phase rotation (*Z* → *Ze^iφ^*), which makes the cubic term the lowest-order admissible nonlinearity. We therefore use the CGLE as a lowest-order effective description of the TCF, rather than as an exact microscopic model of cortical dynamics.

Accordingly, we estimated the nonlinear flux from the conservative transfer of waveaction mediated by the cubic term with imaginary coefficient, *ic_i_*|*Z*|^2^*Z* (see Methods). Since this flux is proportional to *c_i_*, its direction depends on the sign of *c_i_*, which we therefore estimated by fitting the CGLE to the observed TCF dynamics (Supplementary Figure 5, see Methods). The coefficient *c_i_* was significantly negative in both hemispheres (left: mean −0.0570, 95% CI [−0.0625, −0.0515], t = −20.3, N = 951; right: mean −0.0659, 95% CI [−0.0716, −0.0603], t = −22.9, N = 951; both *p* < 10^−75^).

We then calculated the flux for the normalized term −*i*|*Z*|^2^*Z* since here we are concerned only with the direction of transfer rather than its magnitude (Figure 3a); positive flux values denote downscale transfer (from large to small scales) and negative values upscale transfer (from small to large scales). In both hemispheres, the flux was positive at the three largest-scale modes (*k*_0_ –*k*_2_ ), suggesting downscale transfer, and negative from *k*_3_ onward with a flat plateau over the 57–135 mm range (varying by less than a factor of two across 42 modes), suggestive of an inverse cascade. Near the spectral transition scale (54–55 mm; grey line in Figure 3a), the flux approached zero. These three regimes (i.e., downscale transfer at the largest scales, upscale transfer at intermediate scales, and vanishing transfer at small scales) are qualitatively consistent with the phase lead-lag changes identified by the fourth-order moment (Figure 2b).

**Figure 3.**
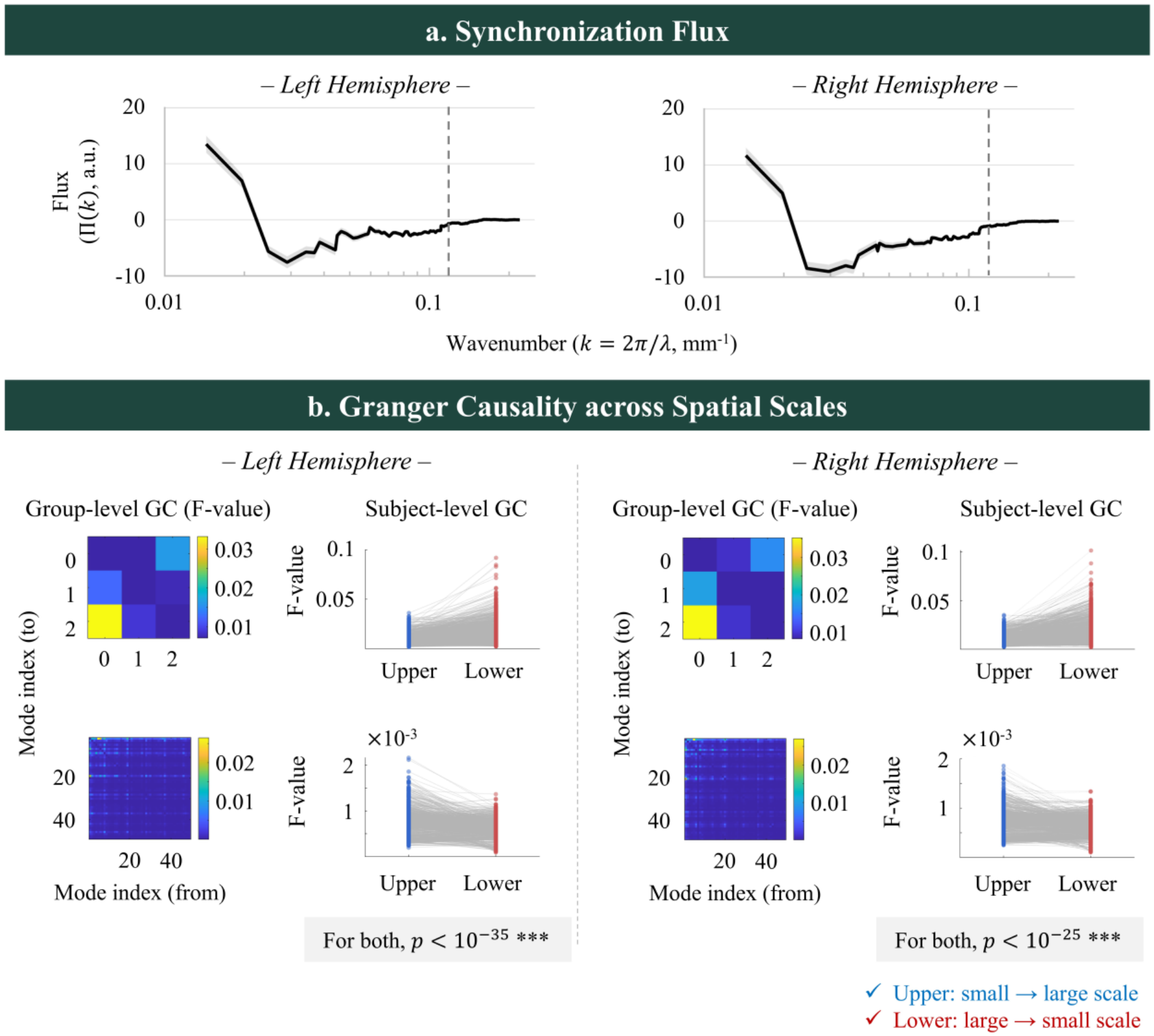
Direction of synchronization transfer across spatial scales. **(a)** Synchronization flux (i.e., waveaction flux) Π(*k*) under conservative cubic nonlinearity −*i*|*Z*|^2^*Z* across wavenumber *k* (see Methods). Positive values denote downscale transfer (from large to small scales) and negative values upscale transfer (from small to large scales). Black lines denote the group-averaged values across participants, and grey shading denotes the 95% CIs. The dashed line marks the transition scale of the synchronization spectrum (Figure 2a). **(b)** Granger causality (GC) among waveaction time series |*Ẑ*(*k*, *t*)|^2^, calculated separately within *k*_0_–*k*_2_ (top row) and *k*_3_–*k*_51_ (bottom row). For each hemisphere—left panels: pairwise-conditional GC averaged across participants (i.e., group-level), with rows indexing the target mode and columns the source mode; right panels: for each participant (i.e., subject-level), GC summed over the upper triangle (blue; upscale) and the lower triangle (red; downscale), connected by a grey line. The difference between upscale and downscale GC was assessed by paired t-tests (statistics reported in the main text).

The nonlinear flux becomes zero for both the phase-shuffled and spectrum-preserved surrogates (Supplementary Figure 6a), as expected when phase relations among modes are removed. We further calculated fluxes for other phase-invariant local nonlinear terms: |*Z*|^4^*Z* and |*Z*|^6^*Z* (Supplementary Figure 6b). Both yielded the same flux profile as the cubic term, including the same sign changes, indicating that the inferred transfer direction is robust to the choice of local nonlinearity.

To corroborate this finding, we further tested the direction of transfer using Granger causality (GC), which does not assume any specific nonlinearity (i.e., equation-free). We extracted the waveaction time series |*Ẑ*(*k*, *t*)|^2^ for each *k* and performed GC analysis separately within the two flux ranges identified above: *k*_0_–*k*_2_ (positive flux) and *k*_3_–*k*_51_ (negative flux). For each participant, the GC matrix was summed over its upper and lower triangles, corresponding to upscale (toward lower *k* ) and downscale (toward higher *k* ) causality, respectively. Then, the two sums were compared by paired t-tests (see Methods). Consistent with the nonlinear flux, downscale causality dominated in *k*_0_–*k*_2_ (left: t = −24.13, N = 940, *p* = 1.88 × 10^−100^; right: t = −27.22, N = 941, *p* = 8.69 × 10^−121^) and upscale causality dominated in *k*_3_–*k*_51_ (left: t = 13.18, N = 950, *p* = 1.51 × 10^−36^; right: t = 10.93, N = 951, *p* = 2.94 × 10^−26^) in both hemispheres (Figure 3b).

To test the robustness of these findings, we repeated the flux and GC analyses using connectivity-based eigenmodes as alternative spatial Fourier bases (see Methods): (1) eigenmodes of the graph Laplacian of connectivity estimated by the EDR, and (2) of EDR connectivity supplemented with rare long-range (LR) connections from diffusion tractography. This choice was motivated by previous observation that these bases reconstruct brain activity comparably to Laplace–Beltrami eigenmodes [32]. Both bases yielded similar flux structures (Supplementary Figure 7), and the corresponding GC analyses reproduced the same transfer direction (Supplementary Figure 8). Since each basis diagonalizes a different linear diffusion operator (each theoretically and empirically supported approximation of signal propagation through anatomical connections [30–32]), the persistence of the same flux structure across all three bases indicates that our conclusion is robust to the choice of approximation.

## Discussion

Our analyses converge on a consistent picture: cortical oscillators collectively organize large-scale synchronization (small *k*) from small-scale fluctuations (large *k*) through an inverse cascade operating over at least 57–135 mm range. In this picture, the long-range phase synchrony is not a static configuration but is sustained by a continual flux across scales; indeed, the sharp break in the synchronization spectrum near 54–55 mm coincides with the scale at which the synchronization flux vanishes. Therefore, these results place the cortex among nonequilibrium systems that maintain large-scale order through continuous exchange with its surroundings.

The inverse cascade offers an account of how the dominance of large-scale activity, reported in recent eigenmode-based analyses [31, 32, 39], is organized: the large-scale modes are actively fed by smaller ones through nonlinear transfer. This account extends the view that long-range phase synchrony arises as eigenmodes of anatomical structure, i.e., through resonance [40]. Under that view, the lowest-order (largest-scale) spatial modes are the least damped and most easily excited, thus predicting large-scale dominance [41–43]. However, the power-law spectrum and the upscale flux in our analysis indicate that large-scale functional organization cannot be fully described by a purely linear resonance and is at least partially maintained by nonlinear transfer.

Interestingly, the fitted CGLE places the TCF close to the conservative NLS limit (i.e., |*b_i_*/*b_r_*|, |*c_i_*/*c_r_*| ≫ 1 ): |*b_i_*/*b_r_*| ≈ 83.2 and |*c_i_*/*c_r_*| ≈ 23.5 for left hemisphere; |*b_i_*/*b_r_*| ≈ 58.1 and |*c_i_*/*c_r_*| ≈ 21.2 for right (see Supplementary Figure 5; cf., [38]). In other words, dissipation in the TCF may be weak, which is the regime that a cascade is meaningful. In this limit, *Q*_4_(*r*) corresponds to the exact waveaction flux [34], so the results in Figure 2b may be read as a proxy for the synchronization flux, although the mapping onto wavenumber scales should be done with caution given the anisotropy of the cortical geometry. In studies of nonlocally coupled oscillators, the ratio of the imaginary to the real parts of the CGLE coefficients is determined by the phase lag of the coupling [28, 29]. Thus, the near-conservative dynamics of the TCF (i.e., close to NLS limit) may reflect significant time delays in cortico-cortical coupling [44–46]. It is noteworthy that the NLS is among the most thoroughly studied nonlinear wave equations and forms the basis of wave-turbulence theory in nonlinear optics and Bose–Einstein condensates [12, 47, 48], situating the cortex within a well-characterized physical framework.

In this context, the *k*^−2^ regime of the synchronization spectrum (see Figure 2a) is particularly notable. In 2D systems such as the cortex, the constant-flux Kolmogorov–Zakharov solution of the NLS cannot form; instead, a cascade is achieved through a near-thermal RJ spectrum (∼*k*^−2^), a state known as a *warm cascade* [12, 33]. The observed exponent may thus suggest a warm cascade of cortical synchronization. The positive flux at the three largest-scale modes can then be interpreted as a *bottleneck phenomenon* [49]: when large-scale dissipation is insufficient, waveaction accumulates at the largest scales and is reflected back toward smaller scales, producing the observed downscale transfer. Below the 54–55 mm scale, the spectrum steepens to *k*^−4^ . We speculate that this reflects the geometry of phase singularities [50, 51], which are indeed visible in the TCF (see Supplementary Video 2), potentially corresponding to the spiral waves recently reported in cortical activity [52, 53].

Given the spectral organization and flux behavior described above, the 54–55 mm scale is a natural candidate for the injection scale, the scale at which synchronization (i.e., waveaction) is injected into the cortical dynamics. Consistent with this interpretation, the flux of the second NLS invariant, the quadratic energy, *E*(*k*) = *ω_k_n*(*k*) ∝ *k*^2^*n*(*k*), remained near zero at scales larger than 54–55 mm (i.e., the regime with upscale synchronization transfer), rose sharply beyond this scale, and stayed positive toward smaller scales, indicating downscale energy transfer (Supplementary Figure 9). Although the quadratic energy is conserved only in the weak-nonlinearity limit, this opposing directionality about the injection scale is the behavior expected from the Fjørtoft argument for two invariants with different *k*-weighting (i.e., *n_k_* versus *k*^2^*n_k_*; see [12]). Establishing this scale as the injection scale, however, will require direct identification of the source—a question for future work.

A caveat is that the neural interpretation of our results is constrained by the temporally low-pass and nonlinear hemodynamic response underlying BOLD signals (e.g., [54]). Although this hemodynamic filter is generally assumed to act independently at each location, such pointwise nonlinearity could in principle mix spatial modes and generate spurious cross-scale interactions. We cannot fully exclude this possibility, which limits how directly the present findings can be attributed to the underlying neural dynamics. Testing whether the cascade persists in direct electrophysiological recordings at finer temporal resolution is therefore an important direction for future work. Nonetheless, the present work captures the self-organization of the large-scale dynamics as seen through the infraslow hemodynamic lens, which is the very regime in which functional dynamics underlying cognition are conventionally characterized (e.g., [55–58]).

## Methods

### HCP-YA dataset and preprocessing

We used resting-state fMRI data from the HCP Young Adult (HCP-YA; 2025 release) [59].

Data acquisition was approved by the Institutional Review Board at Washington University in St. Louis (IRB #201204036; “Mapping the Human Connectome: Structure, Function and Heritability”), and all participants provided informed consent. Our use of this data adhered to the conditions of the HCP data use agreement.

We analyzed the REST1 session, which comprises two ∼15-min runs (eyes open with fixation) acquired with opposite phase-encoding directions (left-to-right, L/R, and right-to-left, R/L) (see [60, 61] for full experimental protocols). We included participants who completed both runs and excluded participants with (i) a Mini-Mental State Examination (MMSE) score of ≤ 26, indicative of cognitive impairment [62]; (ii) mean frame-to-frame head motion (Movement_Relative_RMS_mean) exceeded 0.15 mm in either the L/R or R/L run [63, 64]; or (iii) preprocessing errors in the R/L run as documented in the release notes (https://wiki.humanconnectome.org/, “HCP-Young Adult Data Release Updates: Known Issues and Planned Fixes”). The final sample comprised 951 participants (534 female; mean age 28.71, s.d. 3.69).

All imaging data were acquired at Washington University in St. Louis on a customized 3T Siemens Skyra using a multiband EPI sequence. Structural images were acquired at 0.7-mm isotropic resolution; fMRI was acquired at 2-mm isotropic resolution with a repetition time (TR) of 0.72 s. Further details of the acquisition and processing pipelines are described in [59, 61].

We used the MSMAll-registered surface-based CIFTI fMRI data provided in the 2025 release. The processing pipeline included spin-echo–based (”SEBASED”) intensity bias-field correction [65], and spatial ICA (Reclean) and temporal ICA pipelines applied for noise removal [66].

### Temporal coordination field (TCF)

We modeled the cortex as a continuous field of oscillators and summarized their collective state using a mean-field approximation [28]. First, surface-registered cortical BOLD time-series (fsLR 32k mesh) were band-pass filtered between 0.01 and 0.1 Hz, and the analytic signal at each cortical vertex was obtained by the Hilbert transform. The instantaneous phase *θ*(***x***, *t*) of vertex at location ***x*** and time *t* was calculated as the argument of the analytic signal. The coupling between two cortical locations *x* and *x*′ was approximated by the EDR [30],

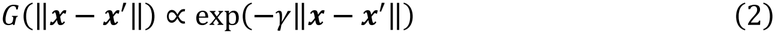

where ‖***x*** − ***x***^′^‖ is the Euclidean distance between the locations and *γ* = 0.18 mm^-1^ is the decay constant that approximates macaque and human tractographies [30, 67].

For each location ***x***, we defined the local order parameter as the coupling-weighted circular mean of the phases of all other oscillators,

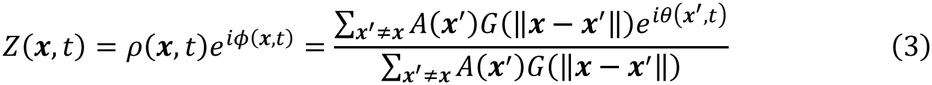

where *A*(***x***^′^) is the surface area associated with the vertex at ***x***^′^, obtained as the lumped (row-summed) mass matrix of the surface mesh so that the sum approximates a surface integral. The resulting complex field *Z*(***x***, *t*) is referred to as TCF. The magnitude *ρ*(***x***, *t*) ∈ [0,1] quantifies the degree of local phase synchronization on ***x***, and the argument *φ*(***x***, *t*) gives the dominant local phase near ***x***. This can be regarded as a continuous limit of the previous adaptation of the local Kuramoto order parameter for neuroimaging data [9], which more closely satisfies the mean-field reduction [28]. The estimation was performed separately for each hemisphere (i.e., left and right).

### Synchronization spectrum

To calculate synchronization spectrum, we decomposed TCF onto Laplace–Beltrami eigenmodes of the cortical surface [31], which serve as a geometry-aware spatial Fourier basis. These are the eigenfunctions *ψ_k_* of the Laplace–Beltrami operator on the cortical surface,

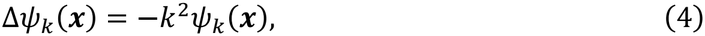

where the eigenvalue of each mode equals −*k*^2^, with *k* denoting the wavenumber. We extracted the first 200 eigenmodes (*k*_0_–*k*_199_, where *k*_0_ corresponds to the constant mode with zero wavenumber) from a midthickness cortical surface mesh (https://balsa.wustl.edu/file/n8ngP) using the code provided by ref. [31], which showed that the reconstruction accuracy of cortical activity saturates well within this range.

At each time *t*, the TCF *Z*(***x***, *t*) was projected onto the eigenmodes to obtain its Fourier coefficients,

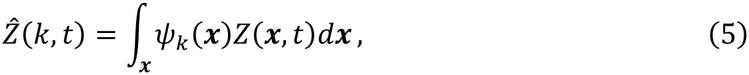

so that each coefficient *Ẑ*(*k*, *t*) captures the contribution of spatial scale *k* to the field at time *t*. Note that since *ψ_k_*(***x***) and *Z*(***x***, *t*) are sampled on the mesh vertices, this surface integral is evaluated as the mass-weighted inner product, *Ẑ*(*k*, *t*) = *ψ_k_*(***x***)^T^*MZ*(***x***, *t*), using a mass matrix *M*. The synchronization spectrum was then calculated as the time-averaged squared magnitude of each coefficient,

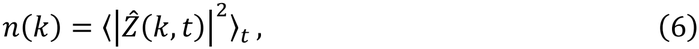

quantifying the waveaction of the TCF carried by each spatial scale.

### Spectrum fitting

We fitted four models to the synchronization spectrum *n*(*k*): a single power law, *n*(*k*) = *ak*^−*b*^; a single exponential, *n*(*k*) = *ae*^−*bk*^; and two-segment versions of each, in which the spectrum was split at a transition wavenumber *k_c_* and the two segments were fitted independently. For the two-segment models, *k_c_* was treated as a free parameter and selected by minimizing the total sum of squared residuals over all possible transitions. Following [68], each model was fitted using two regression approaches corresponding to different error assumptions: linear regression on log-transformed spectrum, log *n*(*k*) , corresponding to multiplicative lognormal error ( *e*^ε^ , *ε*∼N(0, *σ*^2^) ), and nonlinear regression on the untransformed spectrum *n*(*k*) , corresponding to additive normal error ( *ε*∼N(0, *σ*^2^) ). Nonlinear regressions were performed using “lsqcurvefit” in MATLAB, initialized with the corresponding linear regression solution on log *n*(*k*). To compare all models on a common scale, log-likelihoods were evaluated for the untransformed spectrum in both cases. Models were compared using the Akaike information criterion (AIC), its small-sample correction (AICc), and the Bayesian information criterion (BIC). Because the flux changes abruptly over the three largest-scale modes (see Figure 3a), the main fits were performed from *k*_3_ onward. We also repeated the fits with inclusion of *k*_1_ and *k*_2_, which yielded the same preferred model and the same transition point *k_c_* , with only a small change in the exponent. Fits were performed on the group-averaged spectrum, separately for each hemisphere. 95% confidence intervals (CIs) for the model parameters (*a*, *b*, and *k_c_* ) were obtained by a subject-level bootstrap (1,000 resamples): subjects were resampled with replacement, the spectrum was re-averaged over the resampled subjects, and the models were refitted. Full results are given in Supplementary Figure 1.

### Fourth-order moment

Following ref. [34], we calculated the imaginary part of the two-point fourth-order moment of the TCF,

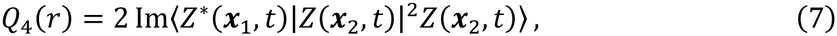

as a function of the geodesic distance *r*. In the main text, we refer to *Q*_4_(*r*) simply as the fourth-order moment. For each participant, run, and hemisphere, we first calculated the temporal average moment for every vertex pair, and took its imaginary part. Vertex pairs were then grouped into 100 equal-width geodesic distance bins, and *Q*_4_(*r*) was obtained by averaging over all pairs within each bin, with each pair weighted by the product of the areas of its two vertices (i.e., *A*(***x***_1_) and *A*(***x***_2_)) to account for non-uniform mesh sampling. Geodesic distances between vertices were calculated on the midthickness surface mesh, with the medial wall excluded, using the SurfDist package [69].

### CGLE fitting

To estimate the nonlinear flux, we first determined the sign of the nonlinear coefficient *c_i_*. Rather than fitting the CGLE (Eq. 1) directly, we used the evolution equation of the waveaction, n(*k*, *t*) = |*Ẑ*(*k*, *t*)|^2^ for numerical stability. From the CGLE, this satisfies

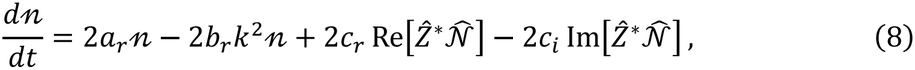

where *N̂* is the Fourier coefficient of the cubic term, *N̂*(*k*, *t*) = ∫_***x***_ *ψ_k_*(***x***)|*Z*(***x***, *t*)|^2^*Z*(***x***, *t*)*d**x***. In this form, the two coefficients of the CGLE (the frequency *ω* and the dispersion *b_i_*) drop out, leaving a real equation with four real coefficients. We calculated *d*n/*dt* for each mode via numerical differentiation (*gradient* function in MATLAB) and estimated the four coefficients by ordinary least-squares regression, with stacking all modes and time points into a single regression with four regressors 2n, −2*k*^2^n, 2 Re[*Ẑ*^∗^*N̂*], and −2 Im[*Ẑ*^∗^*N̂*].

To characterize the balance between conservative and dissipative dynamics (the ratios |*b_i_*/*b_r_*| and |*c_i_*/*c_r_*|), we performed a complementary fit of the full CGLE to the TCF itself. Here *dZ*/*dt* was calculated via numerical differentiation and regressed on *Z*, *ΔZ*, and |*Z*|^2^*Z* at each vertex, with *ΔZ* approximated with the Laplace-Beltrami eigenmodes used in spectrum analysis, *ΔZ*(***x***, *t*) ≈ ∑*_k_* −*k*^2^*Ẑ*(*k*, *t*)*ψ_k_*(***x***). All six real coefficients (*a_r_*, *ω*, *b_r_*, *b_i_*, *c_r_*, *c_i_*) were estimated jointly by complex ordinary least squares over all vertices and time points. The sign of *c_i_* obtained in this way agreed with that from Eq. (8) (see Supplementary Figure 5).

Both procedures were carried out separately for each participant, run, and hemisphere, and coefficients were averaged across runs. Full coefficient estimates and group-level statistics are given in Supplementary Figure 5.

### Nonlinear flux

We calculated the nonlinear flux under −*i*|*Z*|^2^*Z* term. In the evolution equation of the waveaction (Eq. 8), the last term, −2*c_i_* Im[*Ẑ*^∗^*N̂*] , is the contribution arising from the conservative part of the nonlinearity. We therefore defined the waveaction transfer into mode as

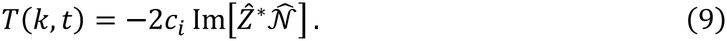

Because ∑*_k_ T*(*k*, *t*) = 0 for a complete basis, this term redistributes waveaction among modes without changing its total. The waveaction flux through wavenumber *k* was defined as

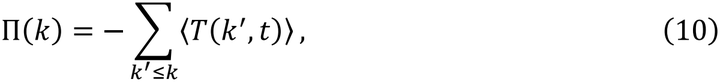

where 〈⋅〉 is temporal averaging. In this definition, positive values denote downscale transfer (from small to large *k*) and negative values upscale transfer (from large to small *k*). Since only the direction of transfer was of interest, we set *c_i_* = −1 according to the sign estimated in CGLE fitting, and fluxes were therefore expressed in arbitrary units. Note that in Figure 3a, the flux approaches zero around the *k*_51_ mode and remains near zero toward higher wavenumbers, confirming that the conservative transfer closes (∑*_k_ T*(*k*, *t*) ≈ 0) within the finite basis set we used.

For calculating flux under different nonlinear terms (|*Z*|^4^*Z* and |*Z*|^6^*Z*), we simply replace |*Z*|^2^*Z* with the target nonlinear term. The flux of the quadratic energy was obtained by weighting the transfer by *k*^2^ during summation,

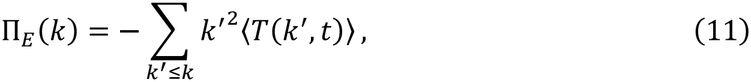

corresponding to *E*(*k*) = *ω_k_n*(*k*) ∝ *k*^2^*n*(*k*).

### Granger causality (GC)

To test the direction of transfer without assuming a specific nonlinearity, we applied GC to the waveaction time series n(*k*, *t*) = |*Ẑ*(*k*, *t*)|^2^. GC was calculated separately within two ranges of modes, *k*_0_–*k*_2_ and *k*_3_–*k*_51_, corresponding to the regimes of positive and negative flux (Figure 3a). For each participant, hemisphere, and range, the time series from the two runs were analyzed separately; each time series (per mode *k*) was demeaned and normalized to unit variance. We used state-space models rather than autoregressive models, because hemodynamic convolution and band-pass filtering introduce moving-average components that bias autoregressive GC estimates [70, 71]. All analyses were performed with the Multivariate Granger Causality 2 (MVGC2) toolbox [72] (https://github.com/lcbarnett/MVGC2).

Model orders were determined in two steps. First, a vector autoregressive (VAR) model order was selected by the BIC over orders 1–32, estimated with the Levinson–Wiggins–Robinson algorithm [73–76]. Second, with the past–future horizon set to twice the selected VAR order, the SS model order was selected by the singular value criterion (SVC) of the canonical correlation analysis subspace algorithm [77, 78]; if the SVC selected an order of zero, the SS order was set equal to the VAR order. The SS model was then estimated with the same subspace algorithm [78], and pairwise-conditional GC was computed from its parameters, where *F_ij_* denotes the GC from mode *k_j_* to mode *k_i_* conditioned on the remaining modes in the range.

An estimate was considered failed, and excluded, if (i) the selected VAR order was zero, (ii) SS order selection or SS model estimation could not be completed, or (iii) the estimated SS model was invalid, e.g., due to explosive dynamics. No estimates failed under (i) or (ii); excluding those failing under (iii) yielded N = 940 and 941 participants for *k*_0_–*k*_2_ and N = 950 and 951 for *k*_3_–*k*_51_ in the left and right hemispheres, respectively.

With modes ordered by increasing *k*, entries above the diagonal (*j* > *i*) represent causality from smaller to larger scales (upscale), and entries below the diagonal (*j* < *i* ) represent downscale causality. We summed the entries of each triangle and compared the two sums across participants using paired t-tests.

### Surrogate data

We used two types of surrogate data. In the phase-shuffled surrogates, the instantaneous phases *θ*(***x***, *t*) were randomly permuted across time points and vertices, as done in [9]. This preserves the distribution of phase values but removes all spatial and temporal structure. The TCF was then constructed from the shuffled phases with the same coupling kernel.

The spectrum-preserving surrogates were generated in the eigenmode domain. The generalized Fourier coefficients of the TCF, *Ẑ*(*k*, *t*), were multiplied by independent random phases drawn uniformly from [0, 2π) for each mode and time point, and were then independently permuted in time for each mode. The surrogate TCF was reconstructed by projecting these modified coefficients back to real space using the same eigenmodes, ∑*_k_ Ẑ*^′^(*k*, *t*)*ψ_k_*(*x*) , where *Ẑ*^′^(*k*, *t*) denotes the surrogated coefficient. This procedure preserves the distribution of |*Ẑ*(*k*, *t*)| for each mode, and hence the synchronization spectrum *n*(*k*), while destroying all phase relations and temporal correlations among modes.

### Connectivity-based eigenmodes

As alternative spatial Fourier bases, we used eigenmodes of the graph Laplacian of two connectivity models, following ref. [32]. The first is the continuous exponential distance rule (EDR), in which the connection weight between vertices *i* and *j* is *W_ij_* = *Ce*^−*γd*(*i*,*j*)^, where *d*(*i*, *j*) is the Euclidean distance. We used *C* = 0.066 following ref. [32], and *γ* = 0.18 mm^-1^, the value used for the coupling kernel of the TCF.

The second (EDR+LR) supplements this EDR with rare long-range (LR) exceptions to the rule, identified from the group structural connectome derived from diffusion MRI tractography. Connections were binned by Euclidean distance (400 bins), and those exceeding the mean of their bin by more than three standard deviations and spanning more than 40 mm were classified as LR exceptions, using the MATLAB code provided in ref. [32]. The tractography data were taken from ref. [31] (file “S255_high-resolution_group_average_connectome_cortex_nomedial-lh.mat”), a vertex-resolution connectome in which streamlines seeded at every vertex of the cortical mesh define the connectivity between vertex pairs (see [31] for details).

For each adjacency matrix, we calculated the normalized graph Laplacian, *L*_norm_ = *D*^−1/2^(*D* − *W*)*D*^−1/2^ , where *D* is the diagonal degree matrix, using the MATLAB code provided in ref. [31]. The eigenvectors of graph Laplacian replaced the Laplace–Beltrami eigenmodes *ψ_k_* in the flux and GC analyses.

Both connectivity-based analyses were restricted to the left hemisphere, for which the tractography data are provided, so that the two bases could be compared on the same hemisphere.

## Data availability

HCP-YA dataset (2025 release) is publicly available through ConnectomeDB powered by BALSA (https://balsa.wustl.edu/).

## Code availability

All analyses in this study were conducted using MATLAB R2025a. The scripts and code supporting the study’s findings are available on GitHub and will be publicly accessible upon the paper’s publication.

## Author contributions

Y.S. conceived the study, developed the methodology, performed formal analysis and validation, created the visualizations, and wrote the original draft. J.C. and V.D.C. contributed to project development through feedback and discussion, provided resources, and reviewed and edited the manuscript. A.I. supervised the study, guided project development through feedback and discussion, provided resources, and reviewed and edited the manuscript.

## Acknowledgement

This work was supported by the National Institutes of Health grant numbers R01MH136665 (to A.I. and J.C.) and R01MH123610 (to V.D.C.), and National Science Foundation grant numbers 2112455 (to V.D.C.) and 2316421 (to V.D.C.).

