## Supplementary Material for "Cortical Signatures of an Inverse Cascade of Synchronization"

### Supplementary Result 1 – $Q_4(r)$ vanishes at thermal equilibrium

#### *1.1 Setting*

Let $Z(\boldsymbol{x})$ denote the complex-valued cortical field (magnitude $\rho$ and phase $\phi$, $Z = \rho e^{i\phi}$) defined on the cortex (see main text). The statistics of the field are described by a stationary probability measure $\mathcal{P}(Z)$, and $\langle \cdot \rangle$ denotes the ensemble average with respect to $\mathcal{P}$ (in practice, the ensemble average is replaced by a temporal average under the assumption of ergodicity). For any functional $f$ of the field, the ensemble average is defined by

$$\langle f \rangle \equiv \int f(\mathrm{Z})\, \mathcal{P}(Z)\, \mathcal{D}Z\,, \qquad \mathcal{D}Z = \prod_{\boldsymbol{x}} d(\mathrm{Re}[Z])d(\mathrm{Im}[Z])\,, \qquad \int \mathcal{P}(Z)\, \mathcal{D}Z = 1. \tag{S1}$$

For two locations $\boldsymbol{x}_1, \boldsymbol{x}_2$, define

$$\mathcal{M}(\boldsymbol{x}_1, \boldsymbol{x}_2) \equiv Z^*(\boldsymbol{x}_1)\, |Z(\boldsymbol{x}_2)|^2\, Z(\boldsymbol{x}_2), \tag{S2}$$

$$Q_4(\boldsymbol{x}_1, \boldsymbol{x}_2) \equiv 2\, \mathrm{Im}\langle \mathcal{M}(\boldsymbol{x}_1, \boldsymbol{x}_2) \rangle\,, \tag{S3}$$

where $Z^*$ denotes the complex conjugate of $Z$. The statistic used in the main text, $Q_4(r)$, is the average of $Q_4(\boldsymbol{x}_1, \boldsymbol{x}_2)$ over all location pairs separated by distance $r$. Writing $Z(\boldsymbol{x}_1) = \rho_1 e^{i\phi_1}$ and $Z(\boldsymbol{x}_2) = \rho_2 e^{i\phi_2}$, Eq. (S3) takes the polar form,

$$Q_4(\boldsymbol{x}_1, \boldsymbol{x}_2) = 2\, \langle \rho_1 \rho_2^3 \sin(\phi_2 - \phi_1) \rangle, \tag{S4}$$

so $Q_4$ measures an amplitude-weighted, directed *phase lead–lag* between the two locations: it is positive when the phase at $\boldsymbol{x}_2$ tends to lead that at $\boldsymbol{x}_1$ and negative in the opposite case. After averaging over location pairs, $Q_4(r)$ captures the tendency for high-amplitude regions to systematically lead or lag in phase (positive indicating lead; negative, lag).

Let $Z(\boldsymbol{x}) = \sum_k a_k \psi_k(\boldsymbol{x})$, where $\psi_k$ are real-valued spatial eigenmodes with wavenumber $k$, and $a_k$ are complex mode amplitudes. Because the $\psi_k$ are real, complex conjugation of the field corresponds to conjugation of every mode amplitude

$$Z^*(\boldsymbol{x}) = \sum\nolimits_k a_k^* \psi_k(\boldsymbol{x})\,. \tag{S5}$$

The Rayleigh–Jeans (RJ) distribution in thermal equilibrium is

$$\mathcal{P}(Z) \propto \exp\left(-\sum_k \frac{|a_k|^2}{n_k}\right) \tag{S6}$$

where $n_k = \langle |a_k|^2 \rangle \propto \frac{1}{\omega_k + C}$, with $\omega_k$ the dispersion relation, and $C$ a constant that may include additional terms associated with other conserved quantities of the field (see [1]).

##### *1.2 Proof*

**Theorem.** If $\mathcal{P}$ is the RJ distribution (Eq. S6), then $Q_4(r) = 0$ for all $r$.

***Proof.*** By Eqs. (S1) and (S2),

$$\langle \mathcal{M}(\boldsymbol{x}_1, \boldsymbol{x}_2) \rangle = \int Z^*(\boldsymbol{x}_1) \, |Z(\boldsymbol{x}_2)|^2 \, Z(\boldsymbol{x}_2) \, \mathcal{P}(Z) \, \mathcal{D}Z \, .$$

Change the integration variable to $Y^*$ defined by $Z = Y^*$. This mapping only flips the sign of $\mathrm{Im}[Z]$, so the absolute value of its Jacobian determinant is 1 and $\mathcal{D}Y^* = \mathcal{D}Y$. Substituting,

$$\begin{aligned}
\langle \mathcal{M}(\boldsymbol{x}_1, \boldsymbol{x}_2) \rangle &= \int Y(\boldsymbol{x}_1) \, |Y^*(\boldsymbol{x}_2)|^2 \, Y^*(\boldsymbol{x}_2) \, \mathcal{P}(Y^*) \, \mathcal{D}Y^* \\
&= \int Y(\boldsymbol{x}_1) \, |Y^*(\boldsymbol{x}_2)|^2 \, Y^*(\boldsymbol{x}_2) \, \mathcal{P}(Y^*) \, \mathcal{D}Y \\
&= \int Y(\boldsymbol{x}_1) \, |Y(\boldsymbol{x}_2)|^2 \, Y^*(\boldsymbol{x}_2) \, \mathcal{P}(Y^*) \, \mathcal{D}Y \, .
\end{aligned}$$

By Eq. (S5), conjugating the field conjugates every $a_k$. Since $|a_k^*|^2 = |a_k|^2$, the distribution (S6) satisfies $\mathcal{P}(Y^*) = \mathcal{P}(Y)$. Hence,

$$\langle \mathcal{M}(\boldsymbol{x}_1, \boldsymbol{x}_2) \rangle = \int Y(\boldsymbol{x}_1) \, |Y(\boldsymbol{x}_2)|^2 \, Y^*(\boldsymbol{x}_2) \, \mathcal{P}(Y) \, \mathcal{D}Y \, .$$

Since $\mathcal{P}(Y)$ and $\mathcal{D}Y$ are real, the right-hand side is the complex conjugate of the same integral with the integrand conjugated:

$$\int Y(\boldsymbol{x}_1) \, |Y(\boldsymbol{x}_2)|^2 \, Y^*(\boldsymbol{x}_2) \, \mathcal{P}(Y) \, \mathcal{D}Y = \left[ \int Y^*(\boldsymbol{x}_1) \, |Y(\boldsymbol{x}_2)|^2 \, Y(\boldsymbol{x}_2) \, \mathcal{P}(Y) \, \mathcal{D}Y \right]^*$$

$$= \langle \mathcal{M}(\boldsymbol{x}_1, \boldsymbol{x}_2) \rangle^*.$$

Thus, $\langle \mathcal{M}(\boldsymbol{x}_1, \boldsymbol{x}_2) \rangle = \langle \mathcal{M}(\boldsymbol{x}_1, \boldsymbol{x}_2) \rangle^*$, meaning that $\langle \mathcal{M}(\boldsymbol{x}_1, \boldsymbol{x}_2) \rangle$ is real for every pair of locations. Therefore,

$$Q_4(\boldsymbol{x}_1, \boldsymbol{x}_2) = 2\,\mathrm{Im}\langle \mathcal{M}(\boldsymbol{x}_1, \boldsymbol{x}_2) \rangle = 0.$$

Accordingly, averaging over all pairs separated by distance $r$ gives:

$$Q_4(r) = 0 \quad \text{for all } r.$$

■

***Remark.*** Note that the only property of Eq. (S6) used here is its invariance under transform $Z$ to $Z^*$, i.e. $\mathcal{P}(Z^*) = \mathcal{P}(Z)$; even its Gaussian form and $n_k$ distribution are not used. The conclusion therefore holds for any stationary distribution with this symmetry.

### Supplementary Figures

*Supplementary Figure 1*

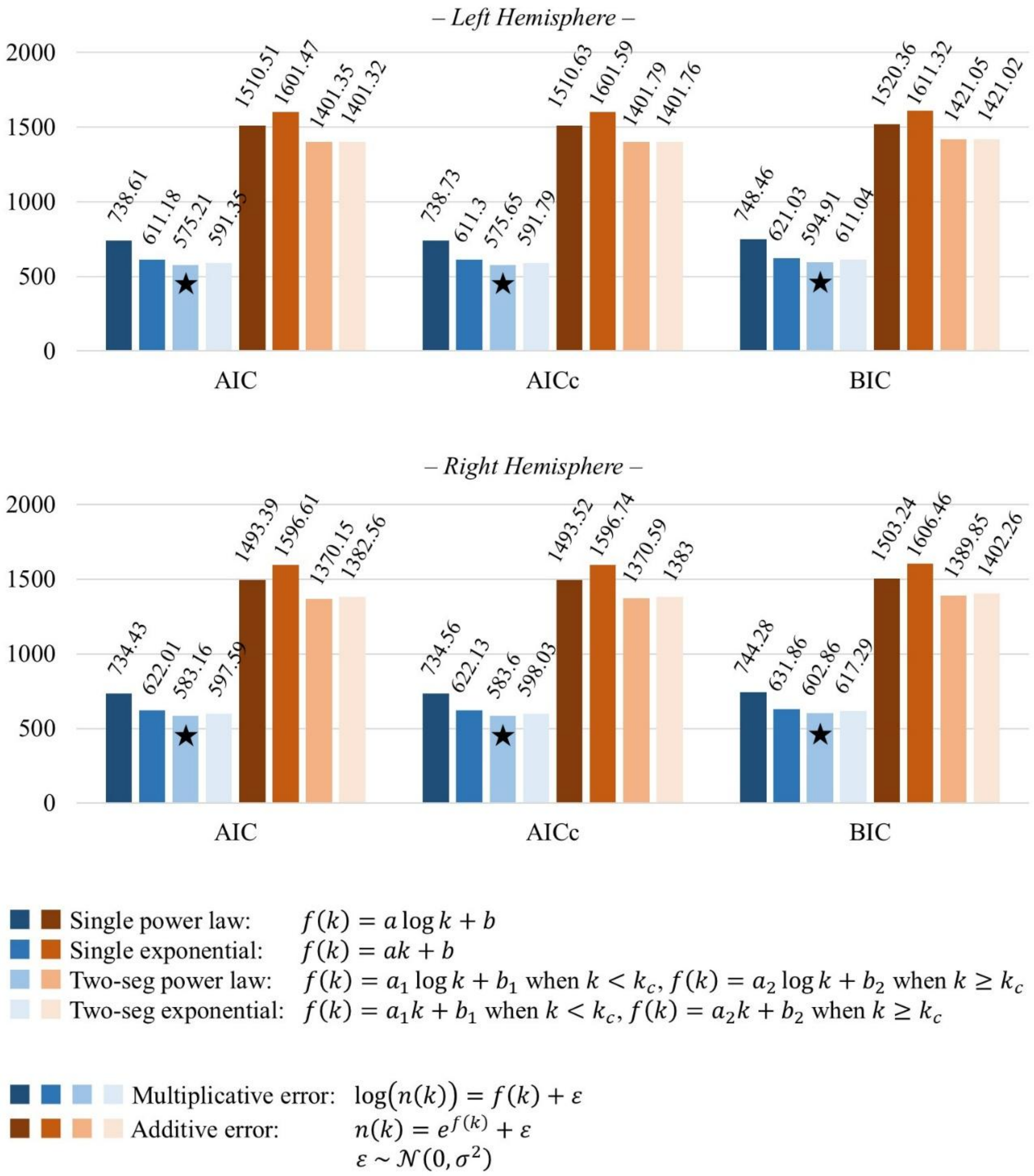


**Supplementary Figure 1.** Curve-type comparison for the synchronization spectrum $n(k)$, assessed by Akaike information criterion (AIC), its small-sample correction (AICc), and Bayesian information criterion (BIC). Four functional forms—single power law, single exponential, two-segment power law, and two-segment exponential (with free transition wavenumber $k_c$)—were each fit under two error assumptions: multiplicative lognormal error (blue), estimated by linear regression on the log-transformed spectrum $\log n(k)$, and additive normal error (orange), estimated by nonlinear regression on the raw spectrum $n(k)$, yielding eight models in total. Log-likelihoods were evaluated on the untransformed spectrum in all cases so that criteria are comparable across error assumptions; fits were performed from $k_3$ onward (see Methods). Lower values indicate a better trade-off between goodness of fit and model complexity; stars (★) mark the best-fitting model.

*Supplementary Figure 2*

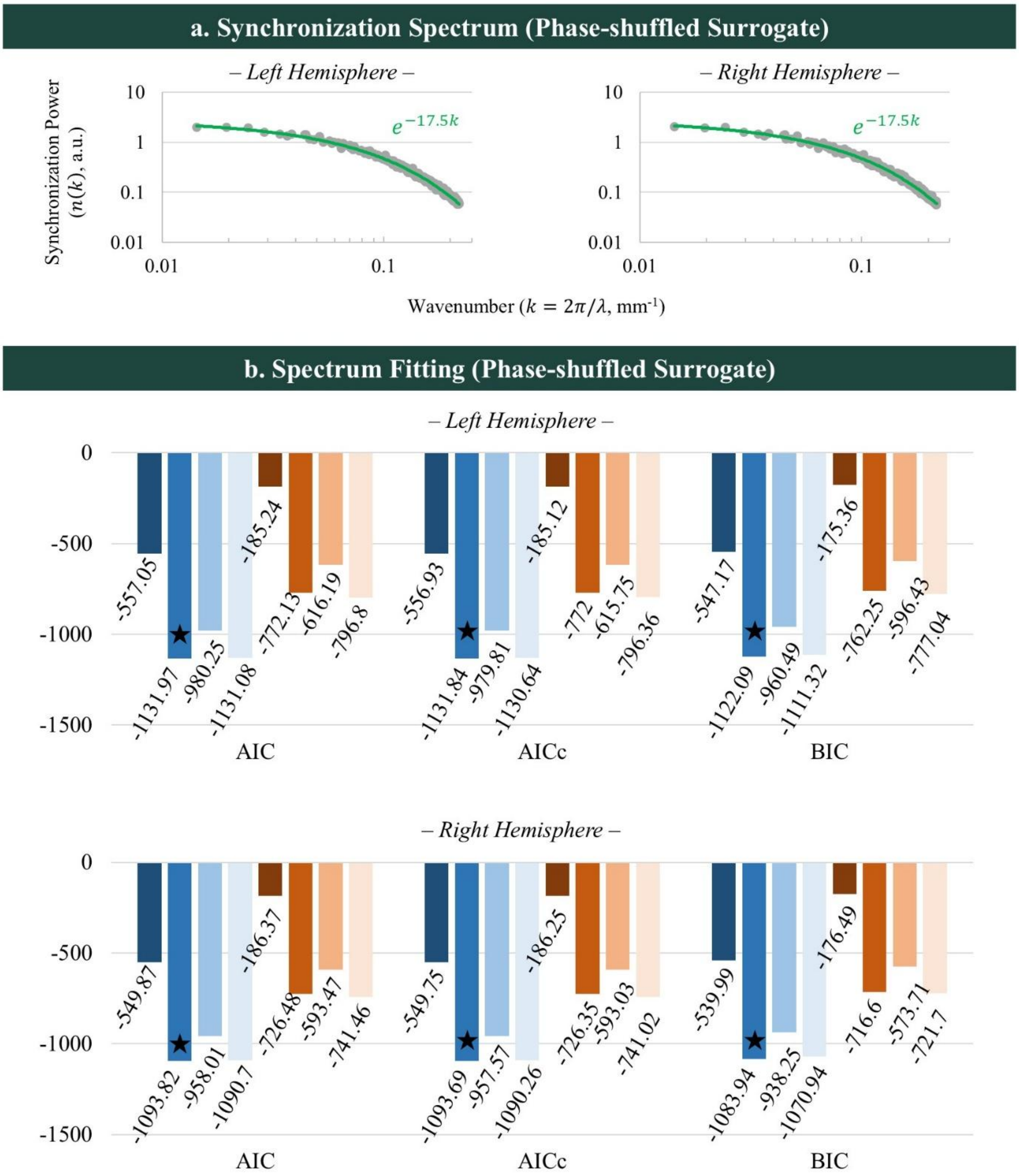


**Supplementary Figure 2.** Synchronization spectrum of phase-shuffled surrogates. **(a)** Synchronization spectrum $n(k)$ computed from phase- shuffled surrogate data (see Methods) for the left and right hemispheres. Grey dots denote group-level spectrum values; the green line shows the best-fitting single exponential. **(b)** Curve-type comparison for the surrogate spectrum, assessed by AIC, AICc, and BIC (same format and color scheme as Supplementary Figure 1). Stars (★) mark the best-fitting model.

### *Supplementary Figure 3*

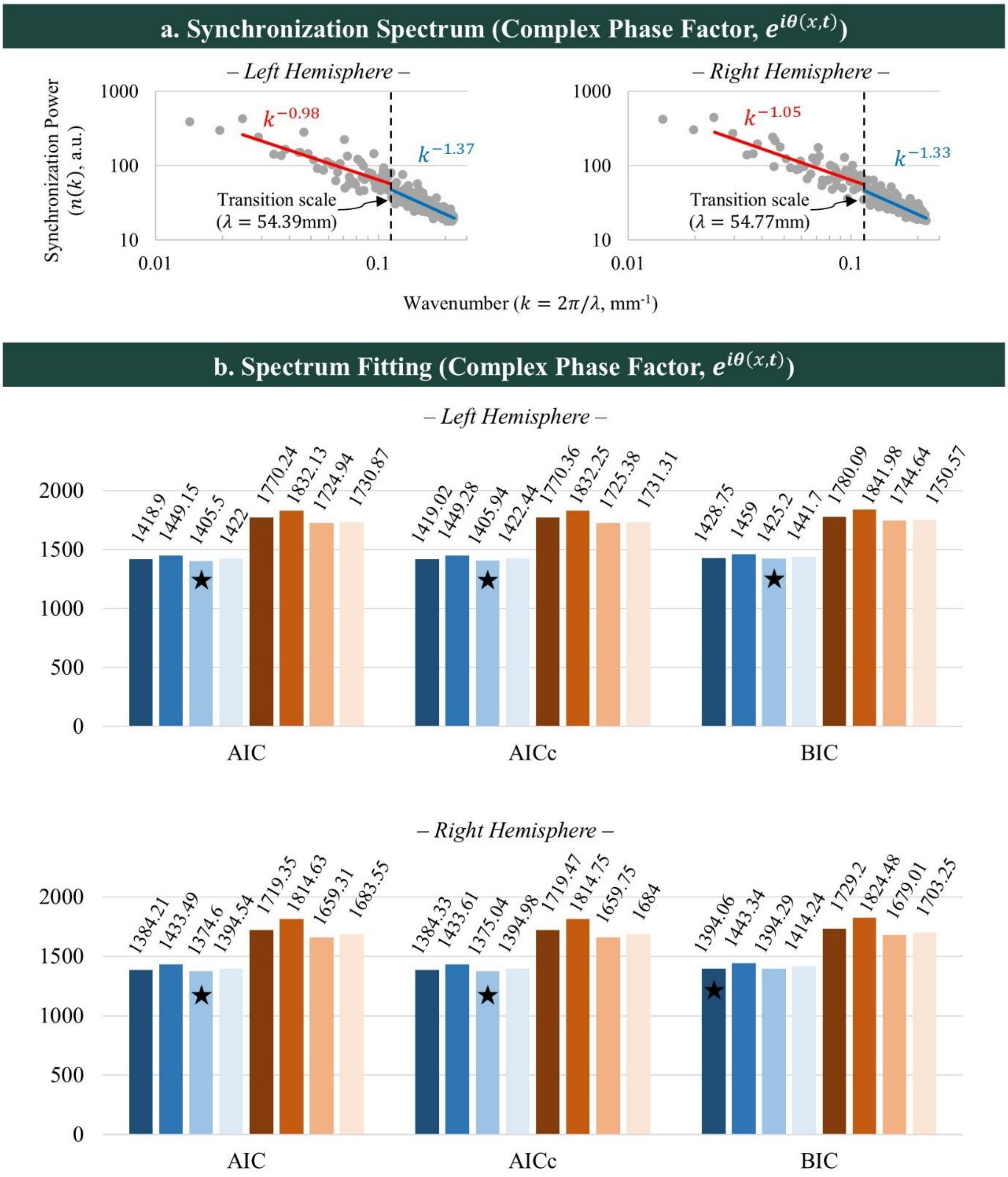


**Supplementary Figure 3.** Synchronization spectrum of the complex phase factor $e^{i\theta(\boldsymbol{x},t)}$. **(a)** Synchronization spectrum $n(k)$ computed from the complex phase factor for the left and right hemispheres. Grey dots denote group-level spectrum values; the red and blue lines show the best-fitting two power laws (selected by AIC). The transition occurs at a scale similar to that of the TCF spectrum (54–55 mm; see Figure 2a in main text). **(b)** Curve-type comparison for the spectrum of the complex phase factor, assessed by AIC, AICc, and BIC (same format and color scheme as Supplementary Figure 1). Stars (★) mark the best-fitting model.

### *Supplementary Figure 4*

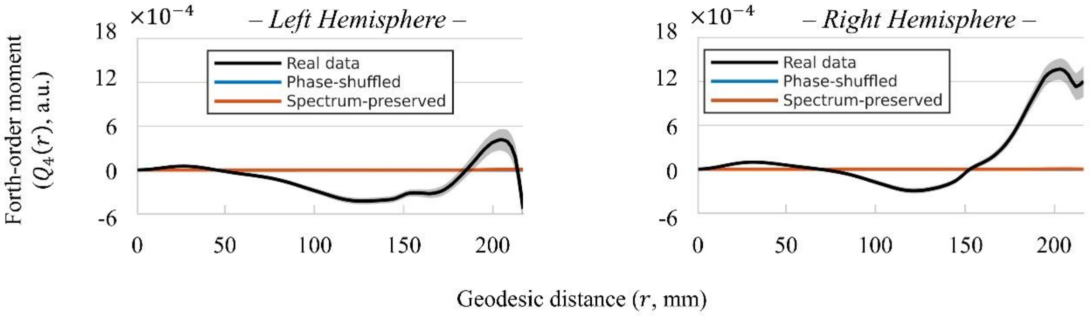



**Supplementary Figure 4.** Fourth-order moment $Q_4(r)$ of the TCF for real empirical data and surrogates. Black lines denote $Q_4(r)$ from fMRI data (reproduced from Figure 2b). Blue lines denote phase-shuffled surrogates; orange lines denote spectrum-preserving surrogates (see Methods). Shaded areas indicate 95% CIs for all three conditions. Both surrogate types yielded $Q_4(r) \approx 0$ (the blue line is largely occluded by the orange), with CIs too narrow to be visible at this scale.

*Supplementary Figure 5*

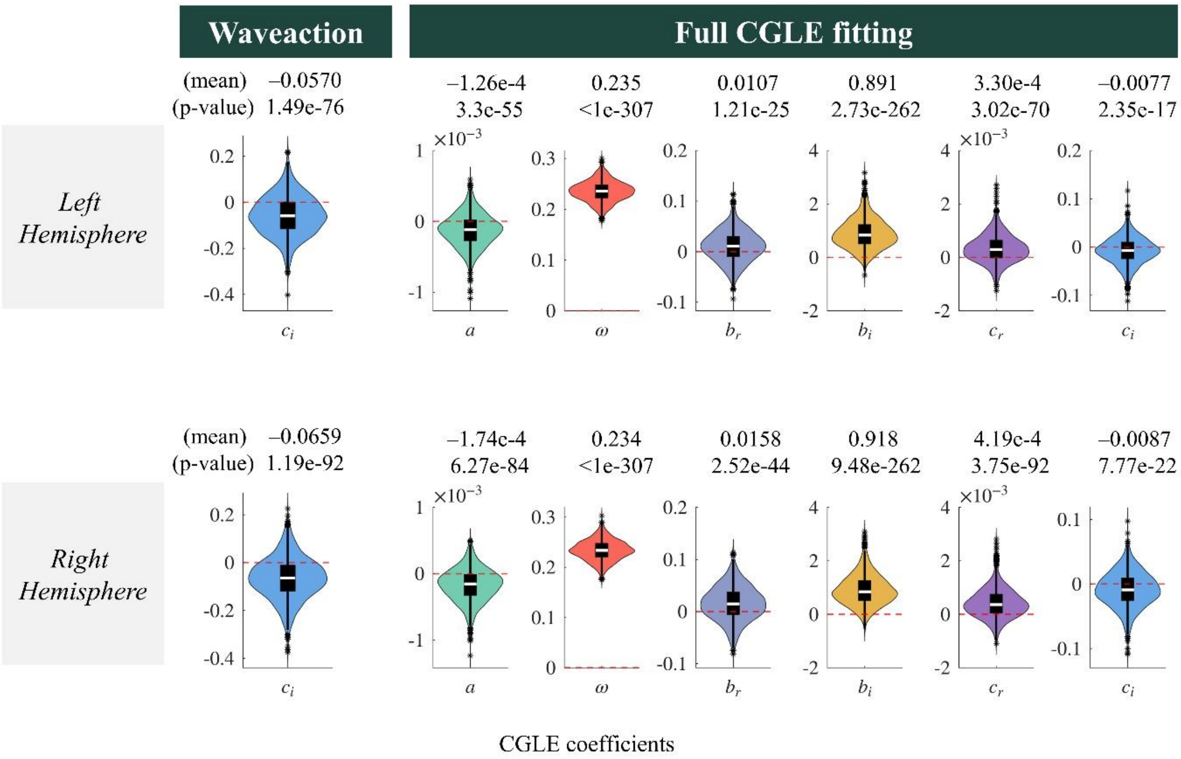



**Supplementary Figure 5.** CGLE coefficients estimated per participant. CGLE is $dZ/dt = (a_r + i\omega)Z + (b_r + ib_i)\Delta Z + (c_r + ic_i)|Z|^2 Z$. Violin plots show the fitted coefficients across participants (N = 951); each participant’s estimate is the mean of the LR and RL runs. Left column (blue): the imaginary nonlinear coefficient $c_i$, estimated from the waveaction evolution (Eq. 8; see Methods). Right columns: all coefficients from the full CGLE fit ($a_r$, $\omega$, $b_r$, $b_i$, $c_r$, $c_i$). Black boxes denote the interquartile range with median; red dashed lines indicate zero. Group means and p-values (one-sample t-tests against zero) are shown above each plot.

*Supplementary Figure 6*

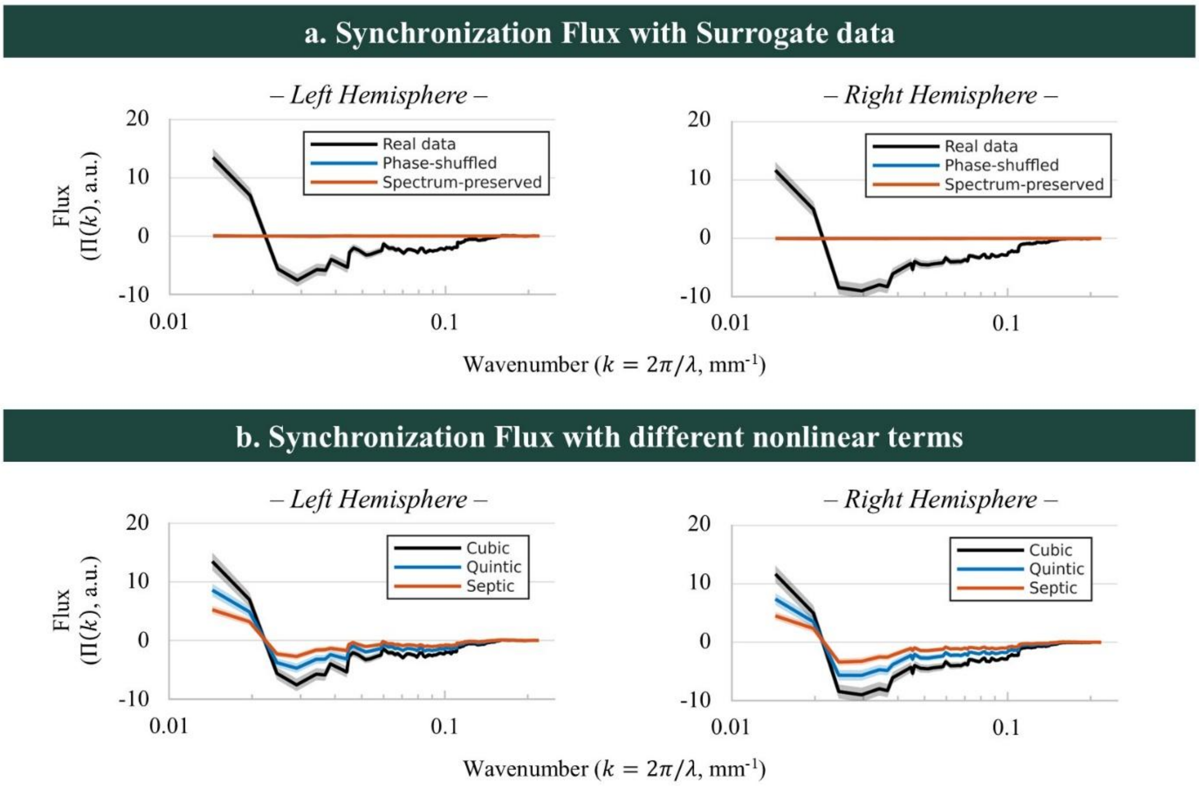



**Supplementary Figure 6.** Synchronization flux (i.e., waveaction flux) for surrogate controls and alternative nonlinear terms. **(a)** Synchronization flux under the cubic nonlinearity $|Z|^2Z$ for real empirical data (black; reproduced from Figure 3a), phase-shuffled surrogates (blue), and spectrum-preserving surrogates (orange). Shaded areas indicate 95% CIs for all three conditions; CIs for surrogates are too narrow to be visible. **(b)** Synchronization flux under different local nonlinear terms: cubic $|Z|^2Z$ (black; reproduced from Figure 3a), quintic $|Z|^4Z$ (blue), and septic $|Z|^6Z$ (orange). All panels show group-averaged values for the left and right hemispheres. Shaded areas indicate 95% CIs for all three nonlinear terms.

*Supplementary Figure 7*

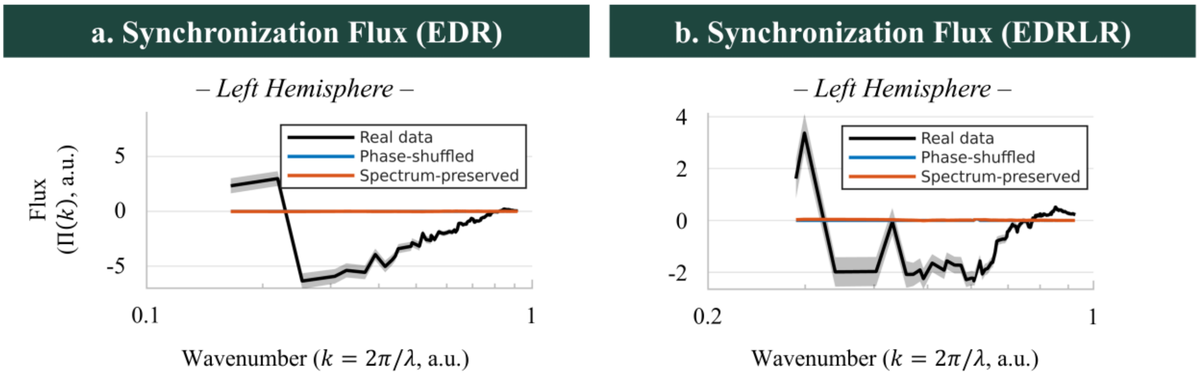



**Supplementary Figure 7.** Synchronization flux using connectivity-based eigenmodes. **(a)** Synchronization flux calculated using eigenmodes of the graph Laplacian of EDR connectivity. **(b)** Synchronization flux calculated but using eigenmodes of EDR connectivity supplemented with rare long-range (LR) connections from diffusion tractography (EDRLR). In both panels, black lines denote empirical data, blue lines phase-shuffled surrogates, and orange lines spectrum-preserving surrogates; shaded area indicates 95% CIs for the empirical data.

*Supplementary Figure 8.*

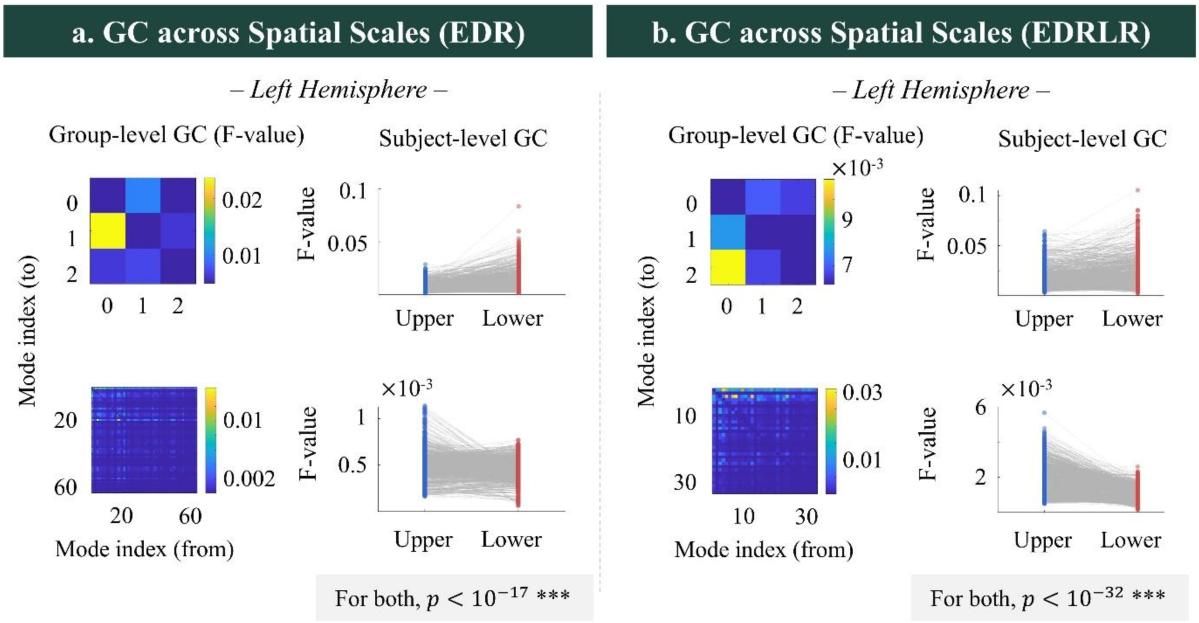



**Supplementary Figure 8.** Granger causality using connectivity-based eigenmodes. **(a)** GC analysis using EDR eigenmodes. Top row: $k_0$–$k_2$ (the positive-flux regime); bottom row: $k_3$–$k_{65}$ (the negative-flux regime); both regimes identified in Supplementary Figure 7a. **(b)** GC analysis using EDRLR eigenmodes. Top row: $k_0$–$k_2$ (the positive-flux regime), and bottom row: $k_3$–$k_{35}$ (the negative-flux regimes); both identified in Supplementary Figure 7b. For each condition—left panels: pairwise-conditional GC averaged across participants; right panels: for each participant, GC summed over the upper triangle (blue; upscale) and the lower triangle (red; downscale), connected by grey lines. The difference between upscale and downscale GC was assessed by paired t-tests. Consistent with the nonlinear flux shown in Supplementary Figure 7, downscale causality dominated in $k_0$–$k_2$ (EDR: $t = -20.92$, $N = 939$, $p = 4.64 \times 10^{-80}$; EDRLR: $t = -12.24$, $N = 942$, $p = 4.60 \times 10^{-32}$) and upscale causality dominated from $k_3$ onward (EDR: $t = 8.61$, $N = 951$, $p = 3.11 \times 10^{-17}$; EDRLR: $t = 31.90$, $N = 951$, $p = 2.22 \times 10^{-152}$).

### *Supplementary Figure 9.*

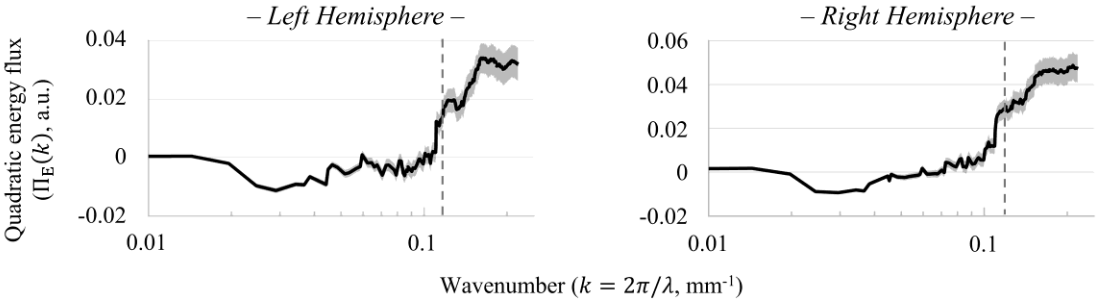


**Supplementary Figure 9.** Quadratic energy flux $\Pi_E(k)$. The flux of the quadratic energy $E(k) = \omega_k n(k) \propto k^2 n(k)$ as a function of wavenumber $k$ (see Methods), shown for the left and right hemispheres. Black lines denote group-averaged values across participants; grey shading indicates 95% CIs. The dashed line marks the spectral transition scale (54–55 mm; see Figure 2a).

### Supplementary Videos

Supplementary Videos 1 and 2 are derived from the resting-state fMRI data of subject 100206 (LR phase-encoding run) in HCP-YA dataset.

**Supplementary Video 1.** Example time-series of the TCF amplitude $\rho(\boldsymbol{x}, t)$.

**Supplementary Video 2.** Example time-series of the TCF phase $\phi(\boldsymbol{x}, t)$.
